# *Ccr2*-Cre^ERT2^ lineage tracing identifies preferential regions of classical monocyte recruitment to early atherosclerosis

**DOI:** 10.64898/2026.12.14.774057

**Authors:** Hisham M. Ibrahim, Sharon J. Hyduk, Marwan G. Althagafi, Myron I. Cybulsky

## Abstract

**Background:** Classical (Ly-6C^hi^, CCR2^+^) monocyte recruitment is a key feature of chronic inflammation and contributes to the pathogenesis of atherosclerosis. Precise quantification of classical monocyte recruitment has been challenging. Here, we present a lineage tracing approach that efficiently labels blood classical monocytes and identifies newly recruited monocytes and new monocyte-derived macrophages in early atherosclerotic lesions.

**Methods:** *Ccr2*-Cre^ERT2^ transgenics were crossed with *Rosa26*^CAG-LSL-tdTomato^ mice to generate *Ccr2* reporter mice. All strains were backcrossed onto the *Ldlr*^−/−^ background. Mice fed either a standard chow diet (SCD) or a cholesterol-rich diet (CRD) received a single dose of tamoxifen to initiate tdTomato expression, which was tracked in blood monocyte subsets over two-weeks. *En face* immunoconfocal microscopy 48h post-tamoxifen, in combination with CD68 cytoplasmic and PU.1 nuclear immunostaining, enabled precise identification and enumeration of monocytes and macrophages in the ascending aortic arch intima. *Cx3cr1*-Cre^ERT2^ transgenic mice were used for comparison.

**Results:** In *Ccr2* reporter mice, tamoxifen induced rapid tdTomato labeling of circulating classical monocytes with a >85% peak labeling index at 48-72h. In contrast, peak labeling of classical monocytes was <25% in *Cx3cr1* reporter mice. Intimal tissue-resident macrophages, which do not express CCR2, were not labeled by tamoxifen administration in SCD-fed *Ccr2* reporter mice and monocyte recruitment was low at 48h. Feeding a CRD for 3 weeks, dramatically increased monocyte recruitment measured 48h post-tamoxifen, whereas macrophages residing in lesions at the time of tamoxifen administration were not labeled. TdTomato^+^ cell clusters were colocalized with foam cells found at downstream and peripheral regions of lesions.

**Conclusions:** A *Ccr2* lineage tracing approach efficiently labels classical monocytes in the blood and over 48h these cells can be tracked to atherosclerotic lesions. The lack of direct labeling of lesion macrophages suggests that recruited monocytes downregulate CCR2 expression in lesions shortly after recruitment.

## Introduction

Inflammation is a therapeutic target in atherosclerosis.^1^ Classical monocytes are recruited from arterial blood to atherosclerotic lesions as part of a chronic inflammatory response and rapidly transform into lipid-laden intimal macrophages that gradually constitute the bulk of foam cells in lesions.^2,3^ Upon maturation in the bone marrow, classical monocytes are released into the blood by CCL2–CCR2 signaling^4,5^ where their half-life is relatively short (<24h).^6^ Classical (Ly-6C^hi^, CCR2^+^, CX3CR1^lo^) monocytes transition into nonclassical (Ly-6C^neg^, CCR2^−^, CX3CR1^hi^) monocytes^6,7^ or after inflammatory recruitment into tissues become monocyte-derived macrophages.^6,8^ Most normal tissues are populated by tissue-resident macrophages from embryonic or perinatal periods.^6^ In the normal arterial intima, the density of tissue-resident macrophages is tightly regulated and dependent on local endothelial cell-derived CSF1.^3^ This population is maintained primarily by local proliferation and retention where incorporation of monocytes is limited.^3^

Tracking of classical monocyte recruitment to mouse atherosclerotic lesions is important but difficult. The purification of blood monocytes for adoptive transfer experiments^9-11^ is challenging as monocytes constitute less than 5% of circulating leukocytes and monocytes are readily activated by trace amounts of endotoxin. Furthermore, male *Sry* gene detection^9^, isotope labeling^10^ and expression of the human CD68-GFP transgene^11^ have bespoke limitations.

Endogenous labeling methods were adopted to track classical monocytes. Based on studies of van Furth and Cohn that used tritiated thymidine to label proliferating monocyte precursors in the bone marrow,^12^ BrdU provided a non-radioactive labeling approach to assess macrophage proliferation and classical monocyte recruitment.^13-15^ BrdU has a very short half-life (<1h); thus, a single injection constitutes pulse-labeling. The approach requires two pulse-labeling intervals – a 2-3h window for detection of local proliferation in the intima and a 24h window to detect local proliferation and recruited classical monocytes, which first appear in the blood after 6h and approach 50% labeling at 18h.^13,14^ Although sensitive, the limitation of the BrdU pulse-labeling approach is that when both proliferation and monocyte recruitment contribute to disease pathogenesis, as in early atherosclerosis, it is difficult to distinguish between dividing and recruited cells and the numerical difference between the 2h and 24h windows only estimates the number of recruited classical monocytes.

The Randolph group developed an *in vivo* fluorescent microsphere labeling approach to compare Ly-6C^hi^ and Ly-6C^lo^ monocyte accumulation in atherosclerotic lesions.^16,17^ Classical monocyte labeling was indirect requiring clodronate-mediated depletion of phagocytes followed by microsphere administration during repopulation. Microspheres engulfed by neutrophils and B lymphocytes are transferred to newly generated bone marrow monocytes.^16^ At day 2, only 8%– 17% of classical monocytes returning to the circulation are labeled.^17^ The direct limitation here was low labeling efficiency and systemic clodronate administration.

Bone marrow transplantation prior to atherogenesis will identify bone marrow-derived myeloid cells in lesions; however, tissue-resident macrophages are also repopulated by donor cells prior to initiation of atherosclerosis.^2,3^ In addition, irradiation reduces lesion progression as a result of lower lipid accumulation in the aorta upon introduction of hypercholesterolemia.^18^ Parabiosis traces partner-derived circulating cells in mice without irradiation. This approach was adopted to compare blood Ly-6C^hi^ monocyte to lesional tissue macrophage chimerism in atherosclerosis.^15^ Parabiosis requires surgery, is associated with surgical complications, requires days for establishment of cross-circulation and up to 2 weeks for blood chimerism, which is variable between parabionts.

Direct visualization of classical and nonclassical monocyte recruitment by intravital microscopy was achieved in *Ccr2*-RFP knockin mice.^19,20^ However, fate mapping using these mice is a limitation because reporter expression under transcriptional control of the *Ccr2* promoter is downregulated in classical monocyte-derived macrophages.^20,21^ This issue is solved by irreversible expression of a reporter, such as the *Rosa26*^CAG-LSL-tdTomato^, that is retained in monocyte-derived progeny when bred to conditional *Ccr2*-Cre^ER^, *Cx3cr1*-Cre^ER^ or *Ms4a3*-Cre/Cre^ERT2^ transgenics.^6,22,23^

Here an established inducible genetic approach is presented that labels mature classical monocytes at a defined interval with high sensitivity and specificity that avoids labeling of multiple myeloid populations such as blood neutrophils and aortic intimal macrophages. A single dose of tamoxifen administered to *Ccr2*-Cre^ERT2^; *Rosa26*^CAG-LSL-tdTomato^ lineage tracing mice bred onto the *Ldlr*^−/−^ background efficiently labels blood classical monocytes where the label is readily detected following recruitment into early atherosclerotic lesions and differentiation into monocyte-derived macrophages. Furthermore, this approach identified a distinct spatial distribution of recruited monocytes.

## Methods

### Animals and Diet

*Ldlr*^−/−^ (B6.129S7-*Ldlr*^tm1Her/J^; Stock No. 002207) mice, *Rosa26*^*LSL-tdTomato*^ mice (B6.Cg-*Gt(ROSA)26Sor*^*tm14(CAG-tdTomato)Hze*^/J; Stock No. 007914), and *Cx3cr1*-Cre^ERT2^ (B6.129P2I-*Cx3cr1*^*tm2*.*1(cre/ERT2)Jung*^/J; Stock No. 020940) were purchased from Jackson Laboratories. *Ccr2-*Cre^ERT2^ mice^24^ were provided by Burkhard Becher (Institute of Experimental Immunology, University of Zürich, Zürich 8057, Switzerland). *Ccr2*-Cre^ERT2^; *Rosa26*^CAG-LSL-tdTomato^; *Ldlr*^−/−^ and *Cx3cr1*-Cre^ERT2^; *Rosa26*^CAG-LSL-tdTomato^; *Ldlr*^−/−^ mice were bred and maintained in accordance with the Canadian Council on Animal Care (CCAC) guidelines and animal use protocols were approved by the Animal Care Committee at University Health Network, Toronto, ON, Canada.

Similar numbers of male and female mice were used. Mice were fed a standard chow diet (SCD) (Teklad Irradiated Global Soy Protein-Free Extruded Rodent Diet, diet # 2920X, Envigo) and at 13 weeks of age they were either used for homeostasis experiments or hypercholesterolemia was induced by switching to a defined semi-purified cholesterol-rich diet (CRD) that contained 1.25% cholesterol and 40% kcal fat (diet # D12108, Research Diets Inc., NJ, USA).

### Tamoxifen Protocol

Tamoxifen (Sigma-Aldrich, Cat. # T5648) stock (20 mg/mL) was prepared in corn oil. A single 4mg intraperitoneal (i.p.) injection of tamoxifen in *Ccr2-*Cre^ERT2^; *Rosa26*^CAG-LSL-tdTomato^ and *Cx3cr1-*Cre^ERT2^; *Rosa26*^CAG-LSL-tdTomato^ mice initiated Cre-mediated excision of the stop sequence in the *Rosa26* locus and thus induced *CAG* promoter-regulated expression of tdTomato.

### Flow Cytometry of Blood Leukocytes

Blood was collected from the orbital sinus using heparin-coated capillary tubes. Erythrocytes were lysed twice for 30 minutes using 1x RBC Lysis Buffer (BioLegend, Cat. # 420302). Cells were stained with antibodies for 30 minutes at 4°C in FACS buffer. Cells were washed, reconstituted in FACS buffer, filtered, run on a Symphony A3 analytical flow cytometer (BD Biosciences) and acquired data were analyzed using FlowJo software (v.10, Tree Star).

### En face Immunostaining

Mice were euthanized by CO_2_ inhalation and immediately perfused with cold PBS^-/-^ followed by paraformaldehyde (4% in PBS^-/-^). Aortas were harvested, microdissected, permeabilized for 45-60 minutes with Triton X-100 (0.5% in PBS^-/-^) and incubated overnight at 4°C with monoclonal rabbit anti-mouse PU.1 and Alexa Fluor® 647 rat anti-mouse CD68. Aortas were washed, incubated with goat anti-rabbit IgG (H+L) Alexa Fluor™ Plus 488 for 60 minutes, quenched using the Vector ® TrueVIEW® autofluorescence quenching kit and mounted on a glass slide with VECTASHIELD® Antifade Mounting Medium.

### Confocal Microscopy and Image Analysis

*En face* confocal images were acquired using a Nikon A1R confocal microscope (Nikon, Tokyo, Japan) equipped with 40x (NA 1.3) oil immersion objectives to image the entire ascending aortic lesser curvature with acquisition of 0.5 μm stacks in the z-plane. All fields acquired were aligned and compressed to generate a complete view of the aortic arch. Imaris software (version 10.1, Bitplane/Oxford Instruments, Zürich, Switzerland) was used for image analysis. Surfaces were automatically drawn for PU.1^+^ monocyte and macrophage nuclei, CD68^+^ pixel macrophage area, and tdTomato^+^ area by thresholded fluorescence intensity. Overlap of pseudo-colored green (PU.1) and red (tdTomato) signals generated a yellow co-localization signal. CD68 was pseudo-colored blue to ensure independent visualization.

### Statistical Analysis

All data are reported as a mean ± standard error of the mean (SEM). Each study consists of 2 to 3 independent experiments. Statistical analyses were performed using GraphPad Prism Software (Version 11.0.2, GraphPad Software Inc., La Jolla, CA, USA). Normality was assessed for all groups using the Shapiro-Wilk test. Parametric analysis used a one-way ANOVA and Dunnett’s post hoc test to compare multiple groups. The exact *P* values are displayed for indicated comparisons. *P* values <0.05 were considered significant. Data from male and female mice were compared separately and combined because similar trends were observed.

## Results

### Efficient and rapid labeling of peripheral blood classical monocytes in *Ccr2*-Cre^ERT2^ transgenic mice

As classical monocyte precursors mature in the bone marrow they upregulate CCR2 expression and are released into the blood by CCR2 signaling.^4^ We therefore obtained *Ccr2*-Cre^ERT2^ mice and bred them onto the *Rosa26*^CAG-LSL-tdTomato^ reporter and *Ldlr*^−/−^ backgrounds. In mice fed a SCD, tdTomato expression in circulating blood leukocytes was assessed over 14 days after a single injection of tamoxifen (Fig. 1A, B). On day 1, >70% of classical monocytes expressed tdTomato, expression peaked on days 2-3 (>85%), then declined (Fig. 1C). In contrast, tdTomato expression was delayed in nonclassical monocytes (Fig. 1C, D), consistent with classical to nonclassical monocyte conversion, and was negligible in neutrophils and lymphocytes (Fig. 1E). Since nonclassical monocytes express abundant *Cx3cr1*, we also evaluated *Cx3cr1*-Cre^ERT2^; *Rosa26*^CAG-LSL-tdTomato^; *Ldlr*^−/−^ mice. TdTomato was expressed by >80% of nonclassical monocytes on days 1-7 post-TAM, with peak expression at >90% on days 2-5 (Fig. S1A). Only 10-20% of classical monocytes (Fig. S1A, B) and <5% of neutrophils and lymphocytes (Fig. S1C) expressed tdTomato.

**Figure 1.**
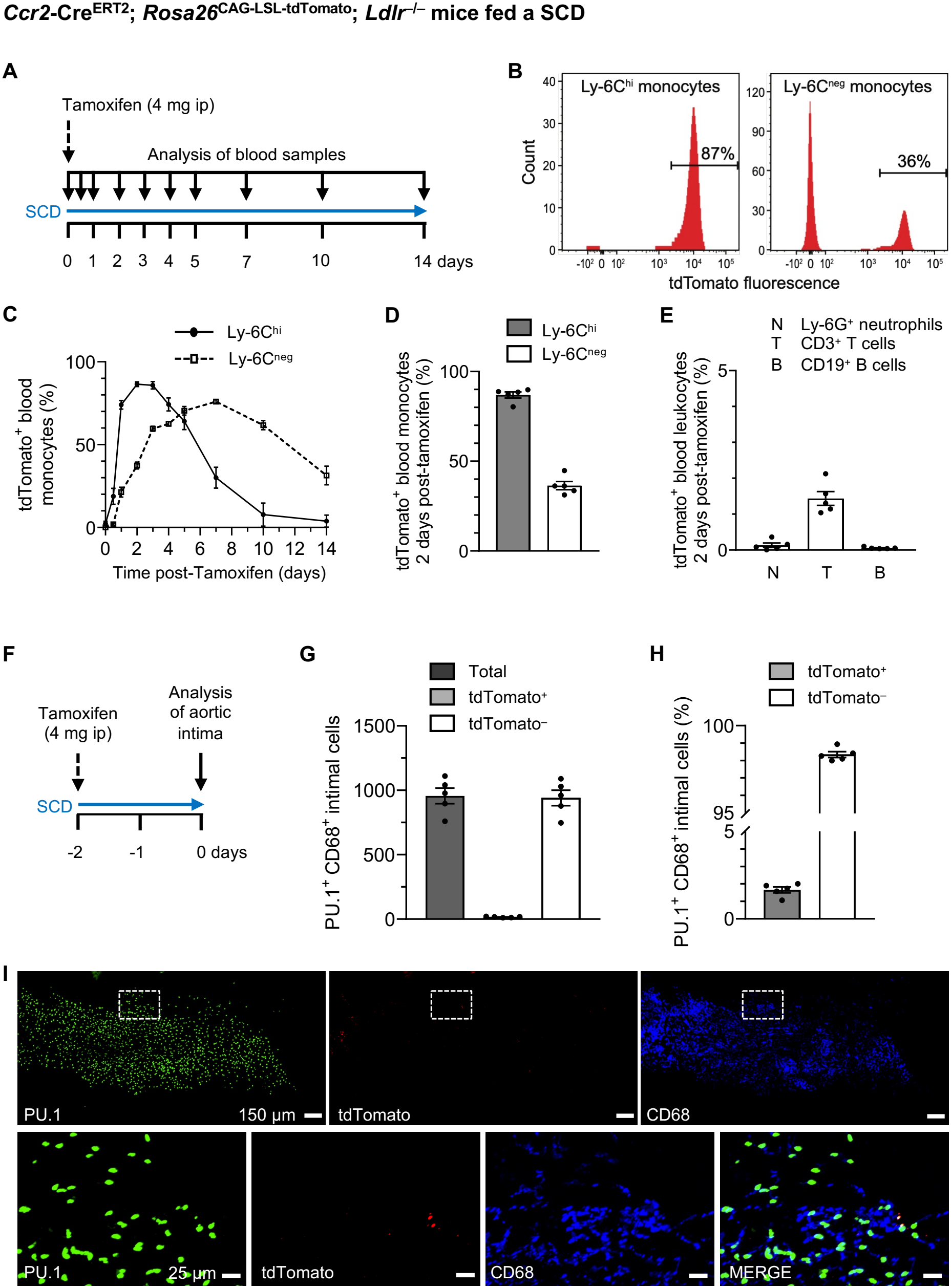
Lineage tracing of classical monocytes during homeostasis. *Ccr2*-Cre^ERT2^; *Rosa26*^CAG-LSL-tdTomato^; *Ldlr*^*–/–*^ mice fed a SCD were used at 13-weeks of age. **(A-E)** Analysis of blood. **(A)** Schematic illustrating the timing of tamoxifen administration and blood sampling. **(B)** Representative flow cytometry histograms showing tdTomato fluorescence 2 days after tamoxifen administration in classical (Ly-6C^hi^) and nonclassical (Ly-6C^neg^) blood monocytes gated as CD11b^+^, CD115^+^ and Ly6G^−^ cells. The gate used to define cells as tdTomato^+^ is indicated. **(C)** Time-course of tdTomato-labeled blood monocytes expressed as percent positive cells. **(D, E)** Percent labeled blood monocytes **(D)** and other leukocyte types **(E)** 48h post-tamoxifen. **(F-I)** Analysis of the ascending aortic arch intima. **(F)** Schematic illustrating the timing of tamoxifen administration and analysis of intimal myeloid cells. **(G, H)** Absolute numbers **(G)** and percent tdTomato^+^ and tdTomato^−^ **(H)** PU.1^+^ CD68^+^ intimal myeloid cells. **(I)** *En face* immunoconfocal images (collapsed z-stacks) from a representative mouse. Low magnification images of the entire ascending arch lesser curvature are shown in the top row. A dashed white rectangle indicates the location of high magnification images in the bottom row. Pseudo-colored PU.1 (green), tdTomato (red), CD68 (blue) and merged images. Magnification bars: 150 µm top row and 25 µm bottom row. The mean ± SEM is plotted in all graphs.

### Labeling of tissue-resident macrophages in the normal ascending aortic arch intima

Tissue-resident macrophages in the normal aortic intima express CX3CR1 but not CCR2 and their lineage can be traced in *Cx3cr1*-Cre^ERT2^ transgenic mice.^2,3^ We assessed if intimal macrophages are labeled 2 days post-tamoxifen in SCD-fed mice (Fig. S1D) using *en face* immunoconfocal microscopy, in combination with CD68 and PU.1 (a monocyte/macrophage nuclear marker^3^), and found that >85% expressed tdTomato (Fig. S1E-G). We then performed a time-course experiment to ascertain how quickly intimal macrophages were labeled (Fig. S2A). The total number of intimal macrophages was comparable at all time points (Fig. S2B). Relative to the 48h post-tamoxifen time point, ∼45% tdTomato labeling was observed at 16h and ∼65% at 24h (Fig. S2C-E), indicative of rapid labeling.

A 2-day labeling experiment was performed in *Ccr2*-Cre^ERT2^; *Rosa26*^CAG-LSL-tdTomato^; *Ldlr*^−/−^ mice (Fig. 1F). Only occasional intimal cells expressed tdTomato representing 1-2% of the total intimal macrophage population (Fig. 1F-H). This confirmed that intimal macrophages do not express CCR2. The tdTomato^+^ cells likely represent recently recruited classical monocytes. Considering the high labeling of peripheral blood classical monocytes at 24h post-tamoxifen (Fig. 1C), steady state recruitment to the normal aortic intima appears to be low.

### Lineage traced classical monocyte recruitment increases in atherosclerotic lesions

Since classical monocyte recruitment to the arterial intima increases during atherogenesis,^25^ we fed *Ccr2*-Cre^ERT2^; *Rosa26*^CAG-LSL-tdTomato^; *Ldlr*^−/−^ mice a cholesterol-rich diet (CRD) for 7, 14 or 21 days and analyzed lesions in the ascending aortic arch 2 days after tamoxifen injection (Fig. 2A). TdTomato labeling of peripheral blood classical monocytes was comparable at all CRD timepoints (Fig. S3A). The abundance of intimal PU.1^+^ CD68^+^ myeloid cells (Fig. 2B) and the CD68^+^ pixel area (Fig. S3B) progressively increased, reaching significance relative to baseline at 14 days of CRD. Intimal myeloid cells increased 3 to 4-fold at 21 days relative to baseline (Fig. 2B) as did the abundance of tdTomato^+^ myeloid cells (Fig. 2C, Fig. S3C), and the percent tdTomato^+^ cells (Fig 2D).

**Figure 2.**
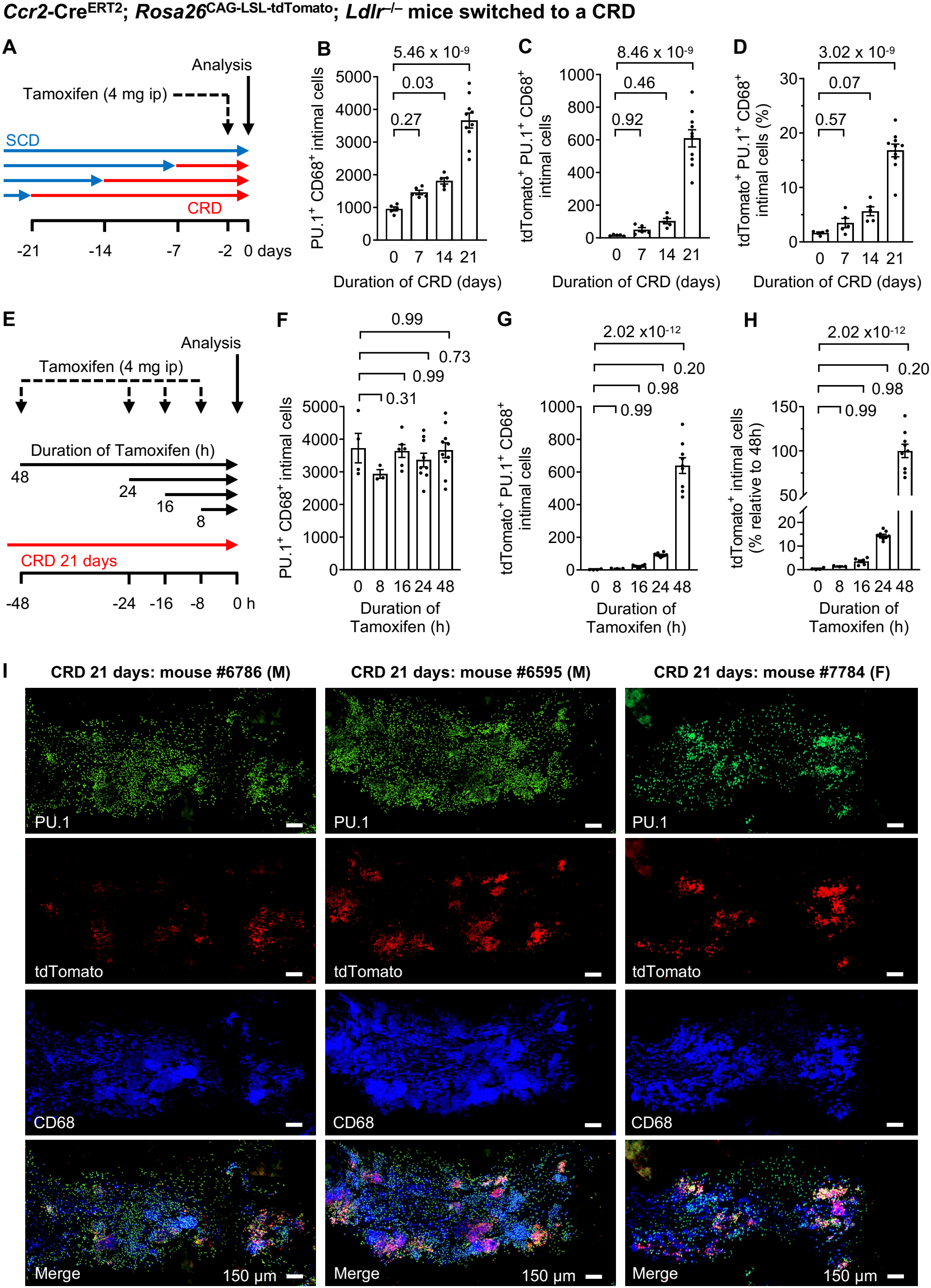
Classical monocyte recruitment is increased and involves distinct regions of early atherosclerotic lesions. *Ccr2*-Cre^ERT2^; *Rosa26*^CAG-LSL-tdTomato^; *Ldlr*^*–/–*^ mice fed a SCD were switched to a CRD at 13-weeks of age. **(A-E)** Analysis of the ascending aortic arch intima by *en face* confocal microscopy at 0, 7, 14 and 21 days after starting the CRD. **(A)** Schematic illustrating the timing of diet switching, tamoxifen administration and analysis of the intima. **(B-D)** Graphs showing absolute numbers of PU.1^+^ and CD68^+^ cells **(B)**, tdTomato^+^ PU.1^+^ and CD68^+^ cells **(C)** and the percent of tdTomato^+^ cells relative to all PU.1^+^ and CD68^+^ cells **(D). (E-H)** Analysis of the ascending aortic arch intima by *en face* confocal microscopy 21 days after starting the CRD. **(E)** Schematic illustrating the timing of tamoxifen administrations and duration of tamoxifen prior to analysis of the intima. **(F-H)** Graphs showing absolute numbers of PU.1^+^ and CD68^+^ cells **(F)**, tdTomato^+^ PU.1^+^ and CD68^+^ cells **(G)** and the percent of tdTomato^+^ cells relative to the 48h time point **(H)**. Mice that did not receive tamoxifen are indicated by the 0h time point. The mean ± SEM is plotted in all graphs. Significant differences from mice fed a SCD **(B-D)** or mice that did not receive tamoxifen **(F-H)** were determined by a one-way ANOVA and Dunnett’s multiple comparisons tests. **(I)** Representative *en face* immunoconfocal images (collapsed z-stacks) showing the entire 21-day lesions in the ascending aortic arch lesser curvatures of 3 mice – 2 males (M) and 1 female (F). Tamoxifen was administered 48h prior to analysis. PU.1 (green), tdTomato (red), CD68 (blue), and merged. Magnification bars: 150 µm.

We used the 21-day CRD time point to investigate if intimal tdTomato^+^ cells were derived from recruited blood classical monocytes. The tamoxifen labeling window was shortened from 48 to 24, 16 and 8h (Fig. 2E). Labeling of classical monocytes in the blood at 12, 24 and 48h post-tamoxifen was 20%, 68% and 87%, respectively (Fig. S4A). The post-tamoxifen interval did not have any effect on total numbers of PU.1^+^ CD68^+^ intimal cells (Fig. 2F) and revealed that the largest increase in tdTomato^+^ cells occurred between 24 and 48h post-tamoxifen (Fig. 2G, 2H, S4C). In fact, at 8, 16 and 24h, the abundance of tdTomato^+^ cells in lesions relative to the 48h time point was 1%, 4% and 14%, respectively (Fig. 2H). These kinetics are most consistent with classical monocyte recruitment since 70-90% are tdTomato^+^ in the peripheral blood 24 to 48h after tamoxifen administration (Fig. 1C, S4A). Detection of classical monocyte recruitment between 0 and 24h post-tamoxifen was inefficient (Fig. 2G, 2H) because the percent of labeled classical monocytes in the blood was much lower (∼20% at 12h) (Fig. 1C, S4A). The data in Fig. 2G and 2H are inconsistent with labeling of endogenous lesion macrophages when considering that labeling kinetics of macrophages in *Cx3cr1*-Cre^ERT2^; *Rosa26*^CAG-LSL-tdTomato^; *Ldlr*^−/−^ mice were more rapid – ∼45% and ∼65% tdTomato^+^ at 16h and 24h, respectively, relative to the 48h post-tamoxifen time point (Fig. S2D).

### Classical monocytes are preferentially recruited to specific regions of early atherosclerotic lesions that contain abundant foam cells

In addition to precise quantification of classical monocyte recruitment, the *Ccr2*-Cre^ERT2^ lineage tracing approach reveals the spatial localization of recruited monocytes. We observed clustering of tdTomato^+^ cells and colocalization in regions with relatively high foam cell density often found near the distal and peripheral borders of 21-day lesions (Fig. 2I, S5). Not all regions with high foam cell density contained tdTomato^+^ cell clusters (Fig. 2I, S5). TdTomato^+^ cells were sparse in regions where intimal macrophages had relatively low CD68 expression and lacked morphological features of foam cells (Fig. 2I, S5). TdTomato^+^ cell clusters were also observed in 7- and 14-day lesions (Fig. S3C), although the abundance of tdTomato^+^ cells was much lower.

## Discussion

In this study, we present a tamoxifen-inducible *Ccr2*-Cre^ERT2^ lineage tracing approach that labels peripheral blood classical monocytes rapidly (within 24h), efficiently (>85% at 48h) and with high specificity (<40% of nonclassical monocytes at 48h and minimal labeling of neutrophils and lymphocytes). Using PU.1 nuclear and CD68 cytoplasmic staining, combined with 3-dimensional image analysis, we could accurately track the abundance and the location of recruited tdTomato^+^ classical monocytes to early atherosclerotic lesions. Furthermore, the presented approach has advantages over previously described methods, including adoptive transfer,^9-11^ parabiosis,^15^ and microsphere^16,17^ or BrdU^13,14^ labeling. Considering the importance of inflammation in atherogenesis, monocyte recruitment may be a viable surrogate marker for atherosclerosis.

TdTomato expression persists as monocytes differentiate into lesion macrophages. Recently, using two tamoxifen injections and a 10-day labeling window, we identified monocyte-derived macrophages in lesions and demonstrated that their maintenance, in contrast to that of tissue-resident macrophages, is not dependent on CSF1.^3^ The high sensitivity and specificity of the *Ccr2*-Cre^ERT2^ lineage tracing assay will enable elucidation of molecular pathways that regulate monocyte recruitment to atherosclerotic lesions and will help avoid assumptions about functions of molecules potentially involved based on assessment of lesion size.

Minimal tdTomato labeling of endogenous macrophages in early lesions is critical for distinguishing recruited monocytes from preexisting macrophages. Monocyte-derived macrophages express CCR2 in many tissues.^22^ Our study suggests that this is not the case in the aortic intima both during homeostasis and atherogenesis. Between 14 and 21 days of CRD, the total number of lesion macrophages increased by ∼2000 cells (Fig. 2B). This increase is a consequence of monocyte recruitment. Yet, when *Ccr2*-Cre^ERT2^; *Rosa26*^CAG-LSL-tdTomato^; *Ldlr*^−/−^ mice were injected with tamoxifen at day 19 of CRD, most PU.1^+^ CD68^+^ cells in lesions did not express tdTomato (Fig. 2). During the 48h labeling window between days 19 and 21, only ∼600 cells were tdTomato^+^ (Fig 2C, 2G) and of these ∼500 appeared 24 to 48h post-tamoxifen (Fig. 2E-H). These kinetics are most consistent with classical monocyte recruitment and not labeling of endogenous macrophages. During homeostasis, <2% of intimal myeloid cells expressed tdTomato 48h post-tamoxifen and these also may be recruited monocytes. Collectively, our data indicate that recruited classical monocytes downregulate CCR2 expression shortly after they are recruited to the arterial intima.

This concept is supported by studies using *Ccr2*-GFP mice, in which GFP expression is regulated by activity of the *Ccr2* promoter. Williams et al., using neonatal *Ccr2*^gfp/+^ mice, showed that GFP^+^ MHCII^−^ intimal cells on postnatal day 1 became GFP^−^ MHCII^+^ macrophages on day 4.^2^ In the lung, lower C*cr2*-regulated reporter expression was found in monocyte-derived lung interstitial macrophages compared to blood classical monocytes.^21^ *In vitro, Ccr2* mRNA and protein are downregulated upon macrophage differentiation of THP-1 cells.^26^

BrdU pulse labeling in *Ldlr*^−/−^ mice suggested that increased classical monocyte recruitment began in 14-day lesions and was even higher in 21-day lesions.^14^ In this study, we found a trend toward increased classical monocyte recruitment in 14-day lesions and a dramatic increase in 21-day lesions (Fig. 2C). With the introduction of a CRD and hypercholesterolemia in *Ldlr*^−/−^ mice, neutral lipid accumulates in intimal macrophages within several days^18,27^ and the number of intimal macrophages increases by ∼50% by day 7 (Fig. 2B). This increase is caused by expansion of *Cx3cr1*-lineage traced tissue-resident macrophages,^3^ whereas monocyte recruitment remains low at the 7-day time point (Fig. 2C). The number of total macrophages in lesions increased dramatically in 21-day lesions (Fig. 2B). This is primarily due to increased monocyte recruitment between 14 and 21 days (Fig. 2C). In contrast, the number of *Cx3cr1*-lineage traced tissue-resident macrophages decreases during this time interval.^3^

Whether classical monocyte recruitment is preferential in specific regions of early atherosclerotic lesions is poorly understood. Previous studies suggested that highest recruitment occurs at lateral lesion borders.^14^ Here we observed that tdTomato^+^ classical monocyte recruitment is highest in regions with foam cells, which are found along distal and lateral borders of lesions in the ascending aortic arch (Fig. 2I, S5). Monocyte recruitment was sparse in regions with very abundant foam cells, and regions populated by lipid-poor macrophages with a dendritic-like morphology (Fig. 2I, S5). We hypothesize that clustering of monocyte recruitment is temporally related to increased local LDL permeability, where LDL enters the arterial intimal regions via endothelial cell transcytosis or paracellular leakage. The fact that regions with very abundant foam cells are not associated with tdTomato^+^ cells may be because monocyte recruitment had occurred prior to tamoxifen injection and suggests that monocyte recruitment to specific regions in lesions is time limited. We favor the possibility that LDL uptake by recruited monocytes and monocyte-derived macrophages reduces extracellular LDL and that macrophage uptake of lipid potentially dampens the production of proinflammatory mediators.^28-31^

TdTomato^+^ monocyte clustering in early lesions is consistent with positive feedback. Recruited monocytes may produce inflammatory cytokines and chemokines that locally amplify further recruitment of blood monocytes. The tamoxifen-inducible *Ccr2*-Cre^ERT2^ lineage tracing approach presented in this study enables future investigation to identify molecular and cellular mechanisms that regulate classical monocyte recruitment during atherogenesis and other inflammatory disorders. Furthermore, the fate of tdTomato labeled monocyte-derived macrophages can be studied in lesions, including cell proliferation and death over time. Therefore, this study introduces an approach that enables elucidation of molecular pathways regulating the biology of monocyte-derived macrophages in atherosclerosis progression.

## Acknowledgements

None.

## Sources of Funding

This work was supported by the Canadian Institutes of Health Research (CIHR) grant FDN-154299 (M.I. Cybulsky). M.I. Cybulsky holds a Tier 1 Canada Research Chair.

## Disclosures

None.

## Supplemental Material

Supplemental Methods Figures S1-S5

Major Resources Tables

## Notes

### Competing Interest Statement

The authors have declared no competing interest.

## References

1. Ridker PM, Everett BM, Thuren T, MacFadyen JG, Chang WH, Ballantyne C, Fonseca F, Nicolau J, Koenig W, Anker SD, Kastelein JJP, Cornel JH, Pais P, Pella D, Genest J, Cifkova R, Lorenzatti A, Forster T, Kobalava Z, Vida-Simiti L, Flather M, Shimokawa H, Ogawa H, Dellborg M, Rossi PRF, Troquay RPT, Libby P, Glynn RJ. Antiinflammatory therapy with canakinumab for atherosclerotic disease. New England Journal of Medicine. 2017; 377:1119–1131.

2. Williams JW, Zaitsev K, Kim K-W, Ivanov S, Saunders BT, Schrank PR, Kim K, Elvington A, Kim SH, Tucker CG, Wohltmann M, Fife BT, Epelman S, Artyomov MN, Lavine KJ, Zinselmeyer BH, Choi J-H, Randolph GJ. Limited proliferation capacity of aortic intima resident macrophages requires monocyte recruitment for atherosclerotic plaque progression. Nature Immunology. 2020; 21:1194–1204.

3. Althagafi MG, Ibrahim HM, Hyduk SJ, Prattas SZ, Roufaiel M, Al-chami E, Scipione CA, Polenz CK, Dick SA, Epelman S, Robbins CS, Cybulsky MI. Arterial resident but not monocyte-derived macrophages require endothelial CSF1. Circulation Research. 2026; 139.

4. Serbina NV, Pamer EG. Monocyte emigration from bone marrow during bacterial infection requires signals mediated by chemokine receptor CCR2. Nature Immunology. 2006; 7:311–317.

5. Tsou C-L, Peters W, Si Y, Slaymaker S, Aslanian AM, Weisberg SP, Mack M, Charo IF. Critical roles for CCR2 and MCP-3 in monocyte mobilization from bone marrow and recruitment to inflammatory sites. Journal of Clinical Investigation. 2007; 117:902–909.

6. Yona S, Kim K-W, Wolf Y, Mildner A, Varol D, Breker M, Strauss-Ayali D, Viukov S, Guilliams M, Misharin A, Hume DA, Perlman H, Malissen B, Zelzer E, Jung S. Fate mapping reveals origins and dynamics of monocytes and tissue macrophages under homeostasis. Immunity. 2013; 38:79–91.

7. Sunderkötter C, Nikolic T, Dillon MJ, van Rooijen N, Stehling M, Drevets DA, Leenen PJM. Subpopulations of mouse blood monocytes differ in maturation stage and inflammatory response. The Journal of Immunology. 2004; 172:4410–4417.

8. Hashimoto D, Chow A, Noizat C, Teo P, Beasley MB, Leboeuf M, Becker CD, See P, Price J, Lucas D, Greter M, Mortha A, Boyer SW, Forsberg EC, Tanaka M, van Rooijen N, García-Sastre A, Stanley ER, Ginhoux F, Frenette PS, Merad M. Tissue-resident macrophages self-maintain locally throughout adult life with minimal contribution from circulating monocytes. Immunity. 2013; 38:792–804.

9. Kim C-J, Khoo JC, Gillotte-Taylor K, Li A, Palinski W, Glass CK, Steinberg D. Polymerase chain reaction-based method for quantifying recruitment of monocytes to mouse atherosclerotic lesions in vivo: enhancement by tumor necrosis factor-alpha and interleukin-1 beta. Arteriosclerosis, Thrombosis, and Vascular Biology. 2000; 20:1976–1982.

10. Swirski FK, Pittet MJ, Kircher MF, Aikawa E, Jaffer FA, Libby P, Weissleder R. Monocyte accumulation in mouse atherogenesis is progressive and proportional to extent of disease. Proceedings of the National Academy of Sciences. 2006; 103:10340–10345.

11. McNeill E, Iqbal AJ, Jones D, Patel J, Coutinho P, Taylor L, Greaves DR, Channon KM. Tracking monocyte recruitment and macrophage accumulation in atherosclerotic plaque progression using a novel hCD68GFP/ApoE−/− reporter mouse—brief report. Arteriosclerosis, Thrombosis, and Vascular Biology. 2017; 37:258–263.

12. van Furth R, Cohn ZA. The origin and kinetics of mononuclear phagocytes. The Journal of Experimental Medicine. 1968; 128:415–435.

13. Jongstra-Bilen J, Haidari M, Zhu S-N, Chen M, Guha D, Cybulsky MI. Low-grade chronic inflammation in regions of the normal mouse arterial intima predisposed to atherosclerosis. The Journal of Experimental Medicine. 2006; 203:2073–2083.

14. Zhu S-N, Chen M, Jongstra-Bilen J, Cybulsky MI. GM-CSF regulates intimal cell proliferation in nascent atherosclerotic lesions. Journal of Experimental Medicine. 2009; 206:2141–2149.

15. Robbins CS, Hilgendorf I, Weber GF, Theurl I, Iwamoto Y, Figueiredo J-L, Gorbatov R, Sukhova GK, Gerhardt LMS, Smyth D, Zavitz CCJ, Shikatani EA, Parsons M, van Rooijen N, Lin HY, Husain M, Libby P, Nahrendorf M, Weissleder R, Swirski FK. Local proliferation dominates lesional macrophage accumulation in atherosclerosis. Nature Medicine. 2013; 19:1166–1172.

16. Tacke F, Ginhoux F, Jakubzick C, van Rooijen N, Merad M, Randolph GJ. Immature monocytes acquire antigens from other cells in the bone marrow and present them to T cells after maturing in the periphery. The Journal of Experimental Medicine. 2006; 203:583–597.

17. Tacke F, Alvarez D, Kaplan TJ, Jakubzick C, Spanbroek R, Llodra J, Garin A, Liu J, Mack M, van Rooijen N, Lira SA, Habenicht AJ, Randolph GJ. Monocyte subsets differentially employ CCR2, CCR5, and CX3CR1 to accumulate within atherosclerotic plaques. Journal of Clinical Investigation. 2007; 117:185–194.

18. Ikeda J, Scipione CA, Hyduk SJ, Althagafi MG, Atif J, Dick SA, Rajora M, Jang E, Emoto T, Murakami J, Ikeda N, Ibrahim HM, Polenz CK, Gao X, Tai K, Jongstra-Bilen J, Nakashima R, Epelman S, Robbins CS, Zheng G, Lee WL, MacParland SA, Cybulsky MI. Radiation impacts early atherosclerosis by suppressing intimal LDL accumulation. Circulation Research. 2021; 128:530–543.

19. Saederup N, Cardona AE, Croft K, Mizutani M, Cotleur AC, Tsou C-L, Ransohoff RM, Charo IF. Selective chemokine receptor usage by central nervous system myeloid cells in CCR2-red fluorescent protein knock-in mice. PLoS ONE. 2010; 5:e13693.

20. Dal-Secco D, Wang J, Zeng Z, Kolaczkowska E, Wong CHY, Petri B, Ransohoff RM, Charo IF, Jenne CN, Kubes P. A dynamic spectrum of monocytes arising from the in situ reprogramming of CCR2+ monocytes at a site of sterile injury. Journal of Experimental Medicine. 2015; 212:447–456.

21. Medina-Ruiz L, Bartolini R, Wilson GJ, Dyer DP, Vidler F, Hughes CE, Schuette F, Love S, Pingen M, Hayes AJ, Fu J, Stewart AF, Graham GJ. Analysis of combinatorial chemokine receptor expression dynamics using multi-receptor reporter mice. eLife. 2022; 11:e72418.

22. Dick SA, Wong A, Hamidzada H, Nejat S, Nechanitzky R, Vohra S, Mueller B, Zaman R, Kantores C, Aronoff L, Momen A, Nechanitzky D, Li WY, Ramachandran P, Crome SQ, Becher B, Cybulsky MI, Billia F, Keshavjee S, Mital S, Robbins CS, Mak TW, Epelman S. Three tissue resident macrophage subsets coexist across organs with conserved origins and life cycles. Science Immunology. 2022; 7:eabf7777.

23. Liu Z, Gu Y, Chakarov S, Bleriot C, Kwok I, Chen X, Shin A, Huang W, Dress RJ, Dutertre C-A, Schlitzer A, Chen J, Ng LG, Wang H, Liu Z, Su B, Ginhoux F. Fate mapping via Ms4a3-expression history traces monocyte-derived cells. Cell. 2019; 178:1509–1525.e1519.

24. Croxford AL, Lanzinger M, Hartmann FJ, Schreiner B, Mair F, Pelczar P, Clausen BE, Jung S, Greter M, Becher B. The Cytokine GM-CSF Drives the Inflammatory Signature of CCR2+ Monocytes and Licenses Autoimmunity. Immunity. 2015; 43:502–514.

25. Swirski FK, Libby P, Aikawa E, Alcaide P, Luscinskas FW, Weissleder R, Pittet MJ. Ly-6Chi monocytes dominate hypercholesterolemia-associated monocytosis and give rise to macrophages in atheromata. Journal of Clinical Investigation. 2007; 117:195–205.

26. Phillips RJ, Lutz M, Premack B. Differential signaling mechanisms regulate expression of CC chemokine receptor-2 during monocyte maturation. Journal of Inflammation. 2005; 2:14.

27. Paulson KE, Zhu SN, Chen M, Nurmohamed S, Jongstra-Bilen J, Cybulsky MI. Resident intimal dendritic cells accumulate lipid and contribute to the initiation of atherosclerosis. Circ Res. 2010; 106:383–390.

28. Spann NJ, Garmire LX, McDonald JG, Myers DS, Milne SB, Shibata N, Reichart D, Fox JN, Shaked I, Heudobler D, Raetz CR, Wang EW, Kelly SL, Sullards MC, Murphy RC, Merrill AH, Jr., Brown HA, Dennis EA, Li AC, Ley K, Tsimikas S, Fahy E, Subramaniam S, Quehenberger O, Russell DW, Glass CK. Regulated accumulation of desmosterol integrates macrophage lipid metabolism and inflammatory responses. Cell. 2012; 151:138–152.

29. Jongstra-Bilen J, Zhang CX, Wisnicki T, Li MK, White-Alfred S, Ilaalagan R, Ferri DM, Deonarain A, Wan MH, Hyduk SJ, Cummins CL, Cybulsky MI. Oxidized low-density lipoprotein loading of macrophages downregulates TLR-induced proinflammatory responses in a gene-specific and temporal manner through transcriptional control. J Immunol. 2017; 199:2149–2157.

30. Kim K, Shim D, Lee JS, Zaitsev K, Williams JW, Kim KW, Jang MY, Seok Jang H, Yun TJ, Lee SH, Yoon WK, Prat A, Seidah NG, Choi J, Lee SP, Yoon SH, Nam JW, Seong JK, Oh GT, Randolph GJ, Artyomov MN, Cheong C, Choi JH. Transcriptome Analysis Reveals Nonfoamy Rather Than Foamy Plaque Macrophages Are Proinflammatory in Atherosclerotic Murine Models. Circ Res. 2018; 123:1127–1142.

31. Ting KKY, Yu P, Dow R, Floro E, Ibrahim H, Scipione CA, Hyduk SJ, Polenz CK, Zaslaver O, Karmaus PWF, Fessler MB, Rost HL, Ohh M, Tsai S, Winer DA, Woo M, Rocheleau J, Jongstra-Bilen J, Cybulsky MI. Oxidized Low-Density Lipoprotein Accumulation Suppresses Glycolysis and Attenuates the Macrophage Inflammatory Response by Diverting Transcription from the HIF-1alpha to the Nrf2 Pathway. J Immunol. 2023; 211:1561–1577.

